# An integrated single-cell atlas resolves malignant and stromal subtype heterogeneity in pancreatic ductal adenocarcinoma

**DOI:** 10.64898/2026.12.01.770369

**Authors:** Yizhe Eric Yang, Qianlin Cui, Changfei Luan, Chinmaya Joisa, Arthi Hariharan, Xianlu Laura Peng

## Abstract

Pancreatic ductal adenocarcinoma (PDAC) comprises basal-like and classical tumor subtypes and tumor-promoting (proCAF) and tumor-restraining (restCAF) subtypes of cancer-associated fibroblasts, both of them being prognostic. Each subtype gene list was derived from a single dataset, and its transferability across datasets is compromised by differences in experimental and analysis protocols. Here we curate 15 single-cell and single-nucleus RNA-seq datasets of primary PDAC, comprising 786,736 cells from 174 samples, and analyze each dataset with one workflow. We call tumor and fibroblast subtypes in every dataset, identify the genes that distinguish them, and integrate the per-dataset gene lists into master lists of the 25 most recurrent genes per subtype. In leave-one-out tests, the fibroblast master list is detected more widely and separates proCAF from restCAF better than lists derived from a single dataset, and the tumor master list improves the detection of basal-like cells and the separation of classical cells. Across 151 patients, basal-like tumors are coupled with proCAF-rich stroma, a relationship that the master lists capture and the single-dataset lists do not. This integrated atlas provides a reference for malignant and stromal subtype heterogeneity in PDAC, and the master lists are reusable for scoring tumor and fibroblast subtypes in new single-cell datasets.

## Introduction

Pancreatic ductal adenocarcinoma (PDAC) remains one of the most lethal human malignancies, with a five-year relative survival of only about 8%, and pancreatic cancer is projected to become the second leading cause of cancer death in the United States by 2030^1,2^. The poor prognosis largely reflects late detection and frequent recurrence: among the 15 to 20% of patients eligible for surgery at diagnosis, about three in four recur after resection^3,4^. One distinctive feature of PDAC is its dense stroma, in which cancer-associated fibroblasts (CAFs) are the most abundant cell type^4^. Previous efforts have identified two tumor subtypes and two CAF subtypes that are prognostic independently of each other^5,6^. Characterizing these subtypes across a wide range of experimental data will provide a more faithful picture of tumor and CAF heterogeneity in patients and inform better therapeutic approaches.

Transcriptomic studies of bulk tumors divided PDAC into two, three or four tumor subtypes^5,7,8^, and the schema with two subtypes, classical and basal-like, proved the most replicable^9^, and its signature genes are expressed by the malignant epithelium when tumor and stroma are microdissected^10^. Basal-like tumors resemble the basal tumors of breast and bladder cancer, and patients who carry them have shorter survival and respond poorly to FOLFIRINOX-based chemotherapy^5,9^. PurIST, a single-sample classifier built on eight gene pairs, assigns the subtype of a patient’s tumor without reference to other samples, which carries the classification from the laboratory to treatment decisions for individual patients^9^. Single-cell studies then showed that basal-like and classical cells coexist within the same tumor, in metastatic biopsies^11^ and in primary tumors^12^.

CAFs are heterogeneous in the same way. Depleting myofibroblasts, or deleting the Hedgehog signal that sustains the stroma, produced more aggressive tumors in mouse models^13,14^, which showed that the stroma can both restrain and support tumor. Myofibroblastic and inflammatory CAFs were first distinguished in co-cultures and in tumor tissue^15^, and single-cell profiling added antigen-presenting CAFs^16^. A consensus statement judged it too soon for a definitive nomenclature and proposed that CAF categories rest on function and on robust clinical correlation^17^. DeCAF, a single-sample classifier, is grounded in patient outcome: it classifies CAFs into tumor-promoting CAFs (proCAF) and tumor-restraining CAFs (restCAF), two subtypes that are prognostic independently of the tumor subtype, and the proCAF subtype is more frequent in basal-like tumors^6^. In single-cell data, such subtypes are resolved by subclustering, and SCISSORS was developed to separate closely related and rare cell populations and to identify their marker genes^18^.

These classifications do not transfer easily from one dataset to the next. Each gene list represents the marker genes of a specific population, defined in a specific set of patient samples, with a fixed experimental technique and an idiosyncratic single-cell analysis approach. Tissue dissociation and the choice between single-cell and single-nucleus profiling change which cell types are recovered^19^: CAFs are under-represented when dissociated tissue is profiled by single-cell RNA-seq and well represented in single-nucleus profiles of frozen tumors^20^, and several studies enriched particular compartments before sequencing^16,21^. Published signatures therefore mark only part of the corresponding cells in a new dataset: bulk-derived tumor signatures align only partially with single-nucleus profiles^20^, a signature of an intermediate tumor state was not recovered in an independent cohort^12^, and antigen-presenting CAFs do not form a distinct population in several human datasets^12,22–24^. Integrated PDAC atlases addressed these differences by merging the cells of several studies after batch correction^22–24^. What remains unknown is which marker genes for each subtype hold in each independent dataset and can thus be expected to mark the subtype in the next dataset. In other words, diverse gene lists are now available, yet none is representative across datasets.

In this study, we analyzed 15 single-cell and single-nucleus datasets of primary PDAC with one workflow across datasets, thus building master gene lists from the marker genes that recur most often across datasets. We called basal-like and classical tumor subclusters and proCAF and restCAF subclusters in each dataset, identified the genes that distinguish the paired subtypes, and ranked genes by the number of datasets in which they recur. Integrating the gene lists of the individual datasets in this way resolves the discrepancies between them and yields master lists of 25 genes per subtype. In leave-one-out tests, the CAF master list was detected more widely and separated proCAF from restCAF better than lists derived from a single dataset, and the tumor master list improved the detection of basal-like cells and the separation of classical cells. Scored with the master lists, patients with basal-like tumors carry proCAF-rich stroma, a coupling that the single-dataset lists do not capture. Together, the annotated datasets and the master lists form an atlas that resolves malignant and stromal subtype heterogeneity across the protocols with which PDAC single-cell data are generated.

## Results

### Annotation of 15 PDAC single-cell datasets forms an atlas of major cell types

We curated 15 single-cell and single-nucleus RNA-seq datasets of primary PDAC from 14 published studies^6,12,16,20,21,25–33^ (**Supplementary Table 1**), with the untreated and the neoadjuvant-treated samples of the Hwang study analyzed as two datasets, Hwang U and Hwang T. After quality control, the atlas contains 786,736 cells from 174 samples (**Supplementary Table 2**). Every dataset passed through one workflow (**Fig. 1a**): annotation of major cell types, subclustering and subtype calls of epithelial cells and cancer-associated fibroblasts (CAFs) within each dataset, and ranking of subtype genes by their recurrence across datasets into a tumor master list and a CAF master list.

**Figure 1:**
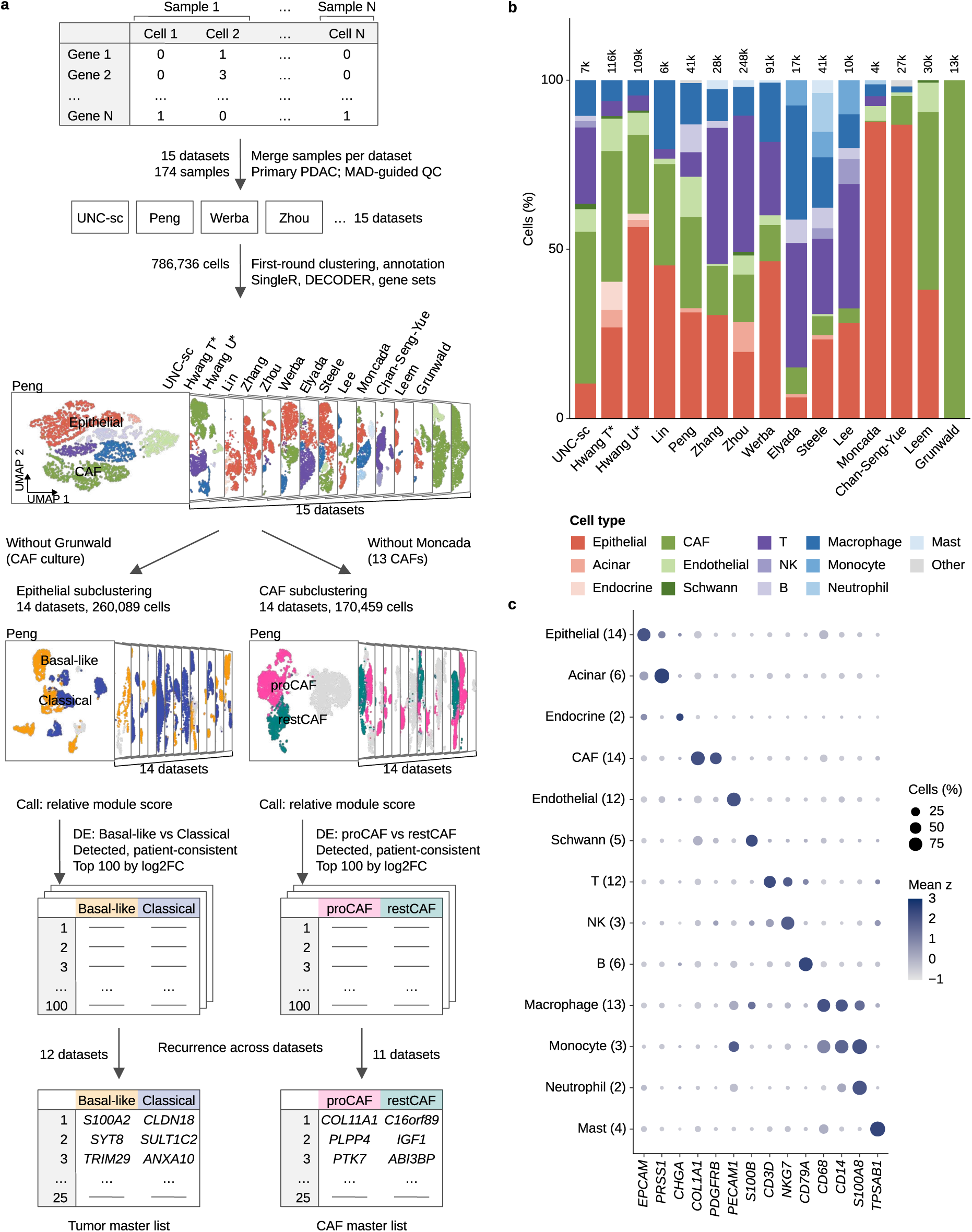
Analysis workflow and cellular composition of 15 primary PDAC single-cell datasets. **a.** Analysis workflow. Each UMAP card is one dataset, with Peng in front, colored by cell type as in b or by subcluster call as in Figs. 3b and 4b. **b.** Cell-type composition of each dataset. Numbers above the bars are total cell counts, and Other refers to labels found in only one dataset. Hwang U and T are untreated and treated samples, and * marks snRNA-seq. **c.** Canonical marker expression across cell types. Color indicates the mean within-dataset z-score across datasets, and dot size indicates the mean percentage of expressing cells. Numbers in parentheses are the datasets averaged.

First-round annotation identified 13 cell types (**Fig. 1b**; **Supplementary Fig. 1a**). A notable proportion of the cells, 75.6%, came from three populations: epithelial cells, CAFs and T cells. The composition of each dataset differed and reflected how each study prepared its samples: Chan-Seng-Yue enriched for epithelial cells, Leem profiled non-immune cells only, and Grunwald consists of primary CAF cultures. In a joint embedding of all 15 datasets after Harmony correction, cells grouped by cell type and datasets mixed (**Supplementary Fig. 1b, c**). Canonical markers were expressed in their expected cell types across datasets (**Fig. 1c**).

### DeCAF clustering settings and a relative-score rule recover CAF subtypes in UNC-sc

We tuned the subclustering settings and the rule for subtype calls in UNC-sc. UNC-sc is the dataset in which the DeCAF study annotated CAF clusters as proCAF or restCAF, two CAF subtypes with prognostic value in PDAC^6^. This annotation gives a reliable validation of the automatic calls and of their confidence check, which makes the calls consistent across datasets without manual inspection.

With parameters chosen automatically by SCISSORS, the 3,268 UNC-sc CAFs formed three clusters, which did not resolve the heterogeneity in the largest cluster: it held both proCAF clusters, two of the three restCAF clusters and the rare apCAF cluster (**Fig. 2a**). With the settings used in the DeCAF study (k equal to the square root of the number of cells, resolution 0.2), the same cells separated into seven clusters, and 3,184 of the 3,264 labeled cells (97.5%) fell in the cluster that matched the CAF cluster annotation generated in the DeCAF study (**Fig. 2c**).

**Figure 2:**
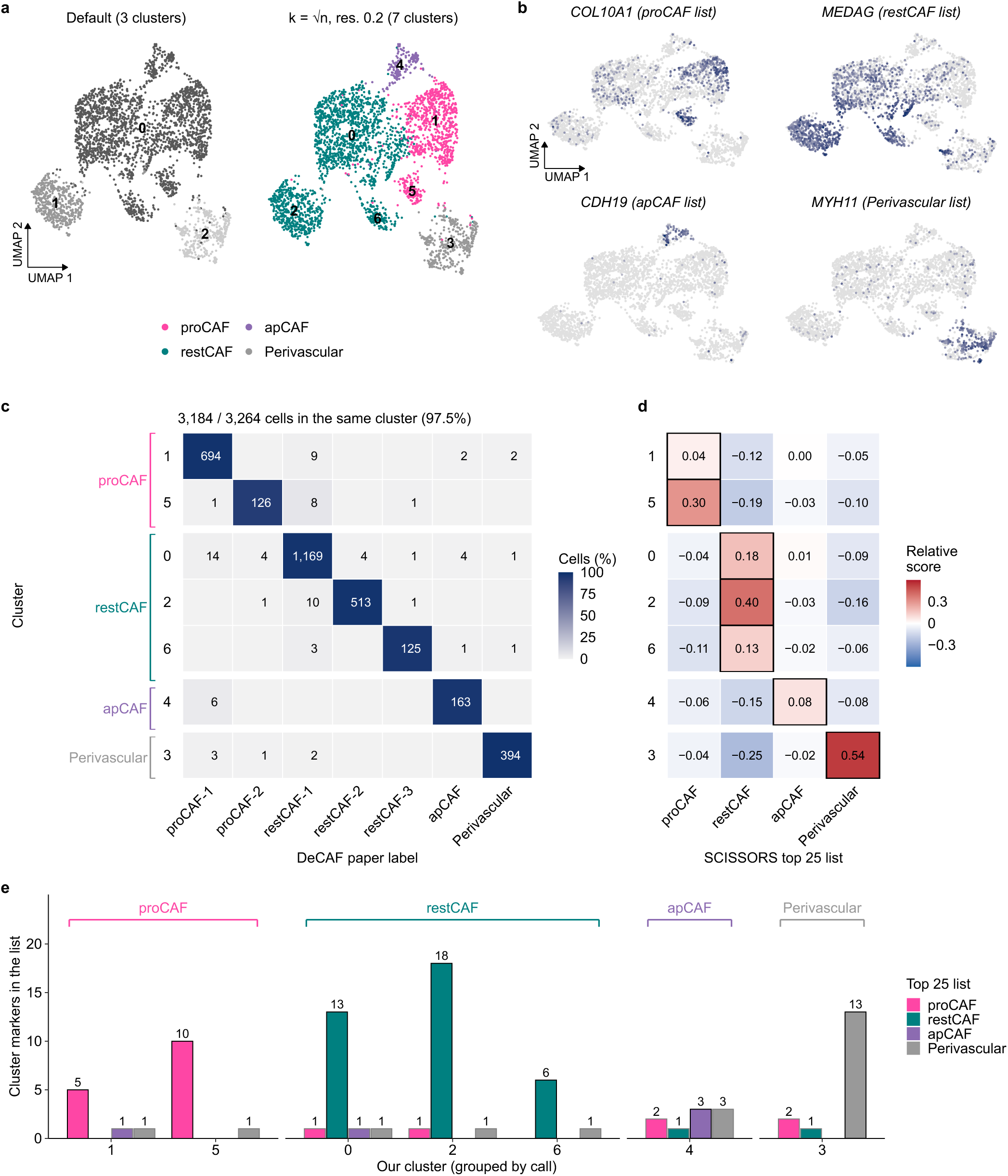
Clustering and annotation of CAF subtypes, illustrated in the UNC-sc dataset and validated against the CAF cluster annotation generated in the DeCAF study. **a.** UMAP of 3,268 UNC-sc CAFs clustered with default parameters (left) or as in the DeCAF study (right, colored by call). **b.** Expression of the most specific gene in each SCISSORS top 25 list. **c.** Our clusters (rows, grouped by call) against the cluster annotation generated in the DeCAF study (columns). Color indicates the percentage of each cluster’s cells, and numbers are cell counts. **d.** Relative score of each SCISSORS top 25 list per cluster; boxes mark the call. **e.** Number of cluster marker genes in each SCISSORS top 25 list.

To call each subcluster, we scored it with the SCISSORS proCAF, restCAF, apCAF and perivascular top 25 lists of the DeCAF study^6,18^. Each cluster’s mean module score was expressed relative to the mean across clusters, so that every subcluster receives a call and the call reflects the heterogeneity across the clusters of a dataset, and the cluster was assigned the list with the highest relative score (**Fig. 2b, d**). This rule called two clusters proCAF, three restCAF, one apCAF and one perivascular. As a marker-based confidence check, we counted the marker genes of each cluster that belong to each list; the marker-based call agreed with the relative-score call in all seven clusters (**Fig. 2e**). These parameters were applied uniformly to all the other datasets in this study, and the calls and the confidence check used the same criteria.

### The malignant subtype landscape across 14 datasets yields a recurrent tumor master list

Subclustering the epithelial cells of the 14 datasets that contain them gave 6 to 16 subclusters per dataset (**Fig. 3a**; **Supplementary Fig. 2**). Each subcluster was called basal-like or classical by the relative score of the Moffitt tumor lists^5^, and a subcluster was usable when DECODER weights^6^ gave the same call. Most epithelial cells were usable, every dataset contained usable subclusters of both subtypes, and the composition of malignant subtypes differed between datasets (**Fig. 3b**).

**Figure 3:**
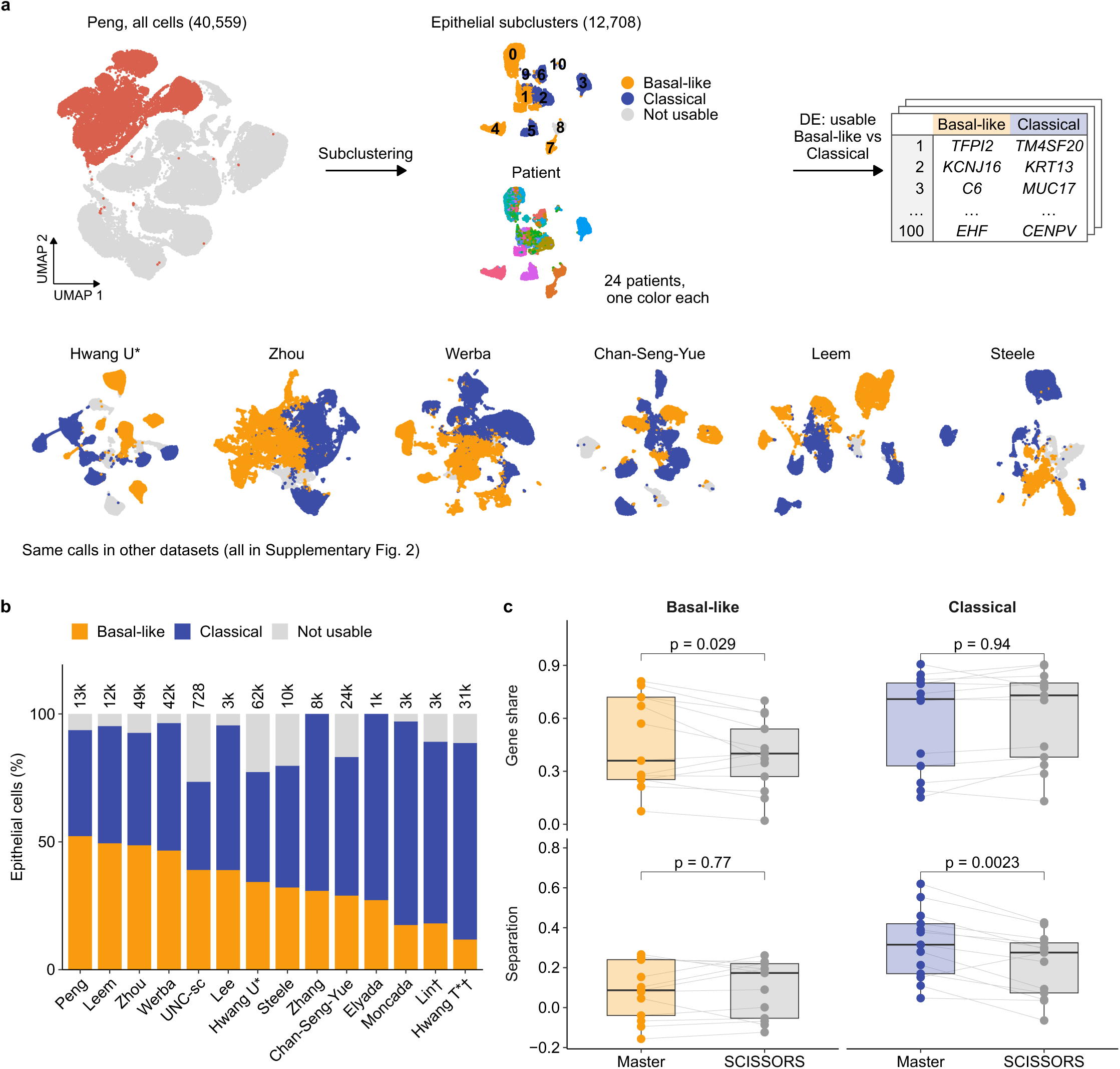
Tumor master list: per-dataset subclusters and leave-one-out comparison with SCISSORS. **a.** Per-dataset steps, shown for Peng: all cells (epithelial cells in color), epithelial subclusters colored by call and by patient, and the top 100 genes of each subtype from differential expression between usable subclusters, which are combined across datasets into the master list (Supplementary Fig. 4a). Numbers in parentheses are cell counts, and numbers on the UMAP are subclusters. Bottom, subcluster calls in six other datasets. **b.** Epithelial cells by subcluster call in each dataset; numbers above the bars are cell counts. Not usable marks calls that disagree with DECODER, † marks datasets not used to build the list and * marks snRNA-seq. **c.** Leave-one-out comparison with the SCISSORS top 25 lists (*n* = 13 datasets). Gene share is the fraction of list genes detected in the matching subtype, and separation is gene share minus that in the other subtype. Lines join the same dataset. Boxes show the median and interquartile range (IQR), and whiskers extend to 1.5 × IQR; *p*, one-sided paired Wilcoxon signed-rank test.

Within each dataset, we compared usable basal-like with usable classical subclusters and kept genes that were detected in at least 20% of the cells of their subtype and changed in the same direction in most patients (**Fig. 3a**). Because the datasets differ enormously in size, a single analysis of all cells would be dominated by the largest datasets; we therefore counted each dataset as one vote. The 100 top-ranked genes per subtype from each of 12 datasets were ranked by recurrence, the number of datasets whose top 100 contained the gene. The 25 most recurrent genes of each subtype form the tumor master list (**Supplementary Fig. 4a**; **Supplementary Table 3**), led by *S100A2*, *SYT8* and *TRIM29* for basal-like cells and by *CLDN18*, *SULT1C2* and *ANXA10* for classical cells. Eight basal-like and seven classical genes also appear in the SCISSORS top 25 lists, which were derived from a single dataset^18^.

We compared the master list with the SCISSORS top 25 lists in a leave-one-out design, in which each dataset was scored with a master list built without it (**Fig. 3c**). Gene share is the fraction of list genes detected in at least 20% of the cells of the subclusters of that subtype, and separation is the difference between this gene share and the gene share in subclusters of the other subtype. The master list represented a higher proportion of its genes in basal-like cells (gene share higher in 10 of 13 datasets, *p* = 0.029) and better distinguished the classical subtype (separation higher in 12 of 13, *p* = 0.0023; one-sided paired Wilcoxon signed-rank tests). Classical gene share and basal-like separation were not higher with the master list (*p* = 0.94 and *p* = 0.77).

### The CAF subtype landscape across 14 datasets yields a recurrent CAF master list

The CAFs of 14 datasets were subclustered with the settings fixed in UNC-sc, giving 3 to 12 subclusters per dataset (**Fig. 4a**; **Supplementary Fig. 3**). We focused on proCAF and restCAF, the subtypes with prognostic value^6^, so that the resulting landscape can support clinical and translational research. Perivascular subclusters, called in all 13 tissue datasets, and apCAF subclusters were annotated and set aside. A proCAF or restCAF subcluster was usable when its relative-score call matched a marker-based call supported by at least three markers. Usable restCAF subclusters were found in all 14 datasets and usable proCAF subclusters in 13; together they held 59.3% of CAFs, and their balance differed between datasets (**Fig. 4b**).

**Figure 4:**
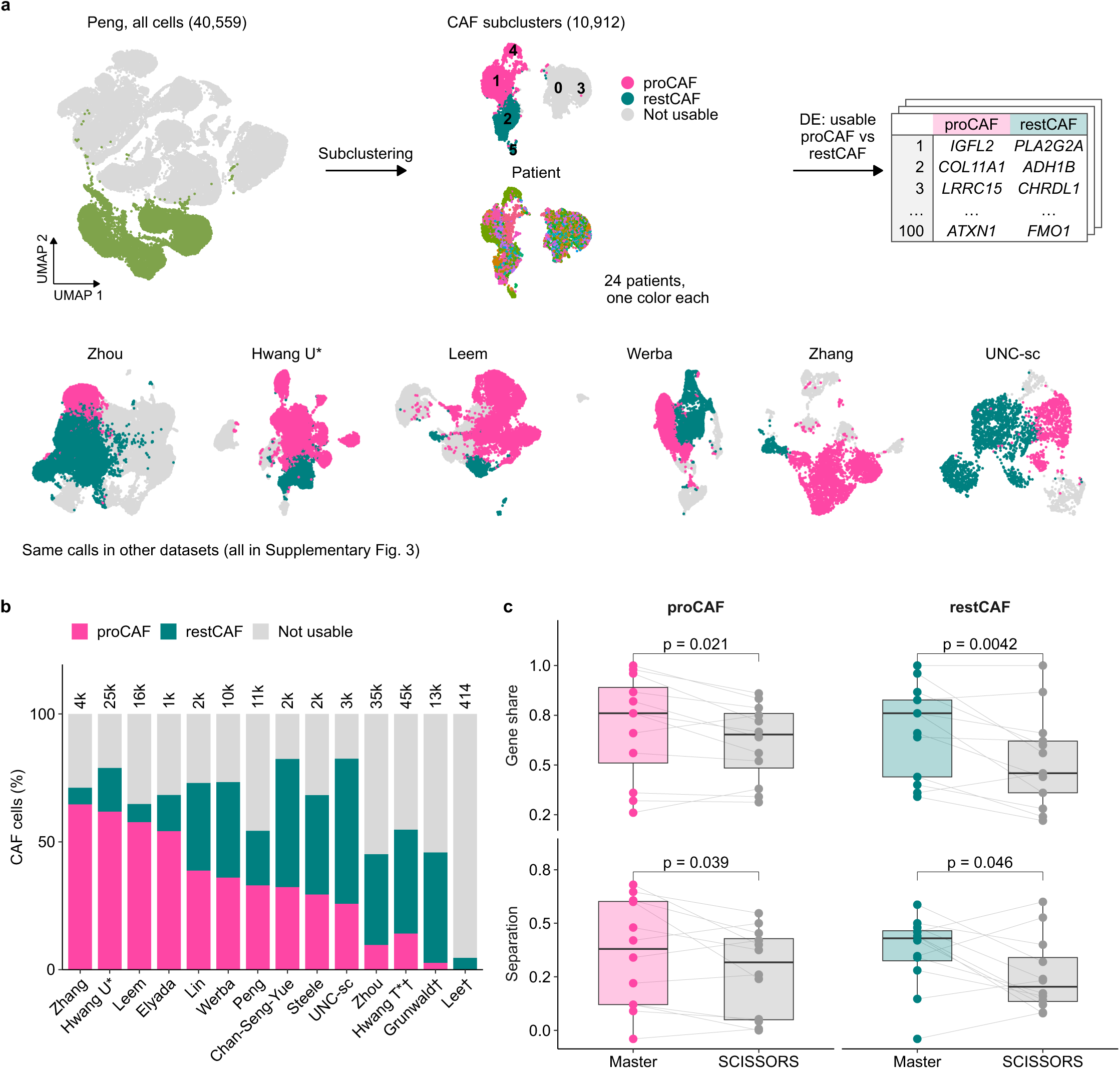
CAF master list: per-dataset subclusters and leave-one-out comparison with SCISSORS. **a.** As in Fig. 3a, for CAFs (master list genes in Supplementary Fig. 4b). **b.** As in Fig. 3b, for CAFs; Not usable marks calls that do not match a confident marker-based call (Fig. 2d, e). **c.** As in Fig. 3c, for the CAF master list (*n* = 12 datasets; 13 for restCAF gene share).

Differential expression between usable proCAF and restCAF subclusters in 11 datasets, followed by the same recurrence ranking, gave the CAF master list (**Supplementary Fig. 4b**; **Supplementary Table 3**). CAF genes recurred more widely than tumor genes: each of the 50 genes was in the top 100 of at least 6 of the 11 datasets, and *COL11A1* was in all 11. The proCAF side is led by *COL11A1*, *PLPP4* and *PTK7*, and the restCAF side by *C16orf89*, *IGF1* and *ABI3BP*.

In the leave-one-out comparison, the CAF master list scored higher than the SCISSORS proCAF and restCAF lists on all four measures (**Fig. 4c**). Gene share was higher for proCAF (*p* = 0.021) and for restCAF (*p* = 0.0042). Separation was higher for proCAF (*p* = 0.039) and for restCAF (*p* = 0.046; one-sided paired Wilcoxon signed-rank tests).

### Master lists capture the coupling of basal-like tumors with proCAF across patients

Tumor and CAF subclusters were called in the same samples, which relates tumor and CAF subtypes patient by patient. In 11 datasets, 151 patients had usable cells in both compartments, and each patient was assigned the majority subtype of its usable tumor cells and of its usable CAFs. A higher proportion of patients with basal-like tumors had proCAF-majority stroma: 58%, against 35% of patients with classical tumors (**Fig. 5a**; *p* = 0.0003, exact Cochran–Mantel–Haenszel test stratified by dataset). The proCAF fraction, taken relative to the mean of each dataset, was likewise higher in patients with basal-like tumors (**Fig. 5b**; *p* = 0.00036, two-sided Wilcoxon rank-sum test). This coupling is consistent with the association between basal-like tumors and proCAF that the DeCAF study found in bulk tumors^6^.

**Figure 5:**
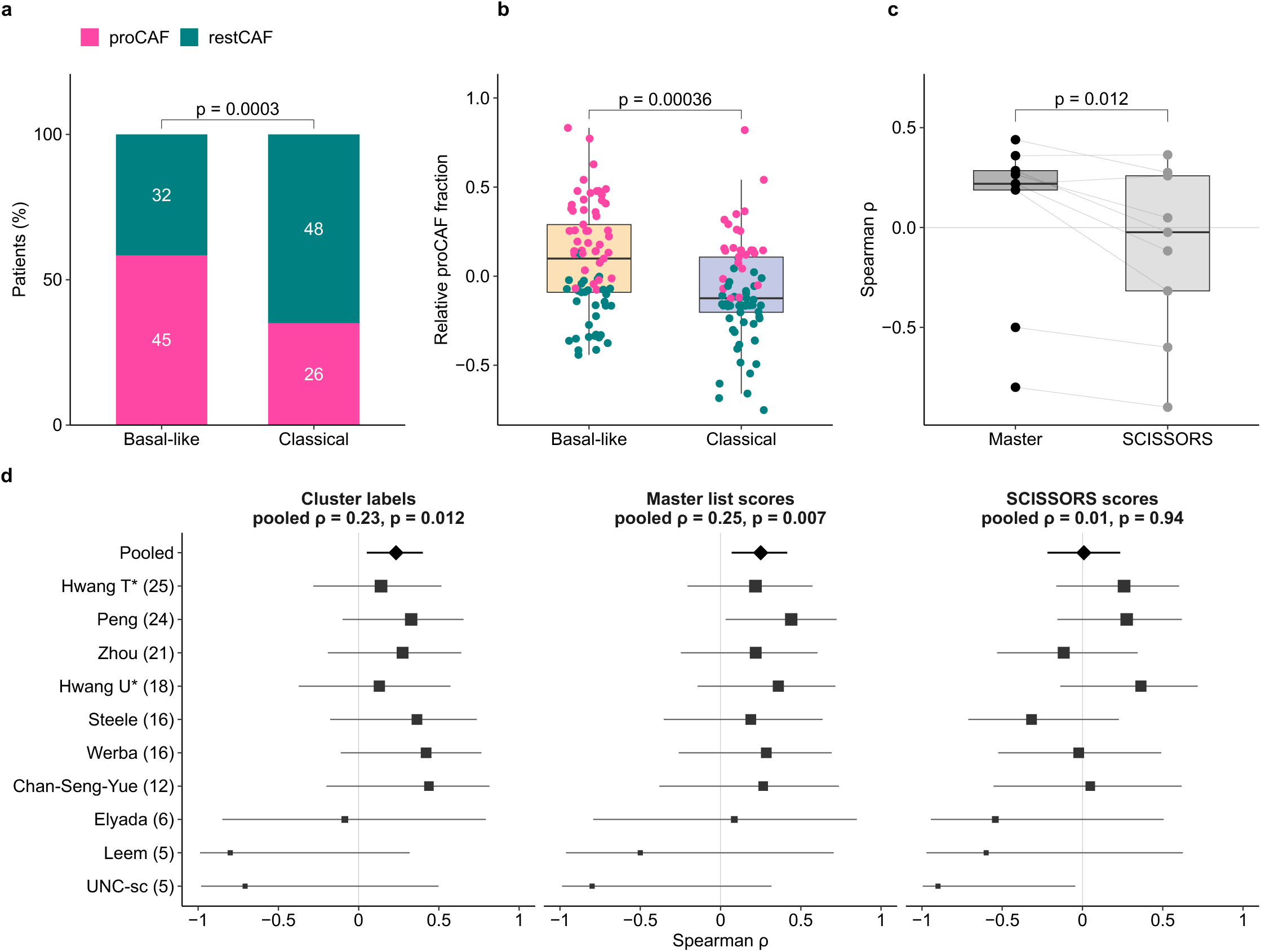
Tumor–CAF subtype coupling across patients. **a.** Patients (*n* = 151) by majority tumor subtype and majority CAF subtype (color); numbers are patient counts; *p*, exact Cochran–Mantel–Haenszel test stratified by dataset. **b.** Relative proCAF fraction (patient minus dataset mean) by tumor subtype (*n* = 77 basal-like and 74 classical patients), with dots colored as in a and boxes as in Fig. 3c; *p*, two-sided Wilcoxon rank-sum test. **c.** Per-dataset Spearman correlation between patient tumor score (basal-like minus classical) and CAF score (proCAF minus restCAF), from leave-one-out master lists or SCISSORS top 25 lists (*n* = 9 datasets). Lines join the same dataset, and boxes are as in Fig. 3c; *p*, one-sided paired Wilcoxon signed-rank test. **d.** Per-dataset correlation between basal-like and proCAF measures from cluster labels, master list scores or SCISSORS scores. Numbers in parentheses are patients, and * marks snRNA-seq. Squares (sized by patient count) show estimates with 95% confidence intervals, and diamonds show the random-effects pooled estimate, which is given above each column.

This patient-level relationship is conserved in master list scores. Within each dataset with at least four patients, we correlated the basal-like fraction with the proCAF fraction across patients and pooled the correlations with a random-effects model, which gave a pooled Spearman ρ of 0.23 (95% CI 0.05 to 0.40; **Fig. 5d**). Scores computed from the leave-one-out master lists gave the same result (ρ = 0.25, 0.07 to 0.41), whereas scores from the SCISSORS lists showed no correlation (ρ = 0.01, −0.22 to 0.23). Within datasets, the correlation was higher with the master lists in seven of nine datasets (**Fig. 5c**; *p* = 0.012, one-sided paired Wilcoxon signed-rank test). The master lists therefore carry the coupling into datasets that did not contribute to them, which suggests that lists built across datasets generalize better than lists derived from one dataset.

## Discussion

In this study, curated master lists of the genes that recur across PDAC single-cell datasets provide a more faithful picture of tumor and CAF subtypes than a list derived from one individual dataset, resolving malignant and stromal subtype heterogeneity in a way that holds across datasets. Analyzing 15 datasets one by one with a single workflow, we found basal-like and classical tumor subclusters in every dataset and proCAF and restCAF subclusters in nearly every dataset. Applied to datasets that had not contributed to them, the CAF master list exceeded the single-dataset lists on every measure, and the tumor master list improved the detection of basal-like cells and the separation of classical cells. The master lists also captured a patient-level coupling between basal-like tumors and proCAF.

The central design choice was to give each dataset one vote. Earlier PDAC atlases merged the cells of several studies and corrected batch effects before clustering^22–24^. Such correction trades the removal of batch effects against the conservation of biological variation^34^, and the authors of two of the atlases named the dependence of their results on the correction method as a concern^23,24^. We kept every dataset intact, so that no correction step stands between the data and the lists, and a gene entered a master list only when it distinguished the subtypes repeatedly, in datasets that differ in tissue dissociation, in single-cell or single-nucleus profiling and in enrichment. The leave-one-out design then tested each list on a dataset that had not contributed to it. Recurrence across tumors has likewise been used to define robust expression programs across cancer types^35^. A gene that recurs under these conditions is the gene most likely to be detected in the next cohort or assay. This matters in practice: when the tumors of one cohort were profiled spatially, only about half of the top genes of its single-nucleus expression programs were detected above background^20^.

The master lists place the DeCAF subtypes within fibroblast programs that were described independently. The proCAF list contains *COL11A1*, a marker of myofibroblastic CAFs in a recent atlas^24^, *RUNX2* and *WNT5A*, genes of a myofibroblastic progenitor program^20^, and *LRRC15*, which marks TGF-β-driven myofibroblastic CAFs^36^ that promote tumor growth in mouse models^37^. Of these, *RUNX2* and *LRRC15* are absent from the single-dataset proCAF list and entered through recurrence across datasets. The restCAF list contains *DPT*, a gene of the universal fibroblasts found across tissues^38^. This suggests that proCAF correspond to activated myofibroblastic states and restCAF to fibroblasts closer to a steady state. The tumor master list recovers markers that other studies use to identify the two subtypes, *S100A2* and *KRT17* for basal-like cells and *CLDN18* and *CEACAM5* for classical cells^11,24^. CAF genes recurred across more datasets than tumor genes, which agrees with the observation that malignant cells cluster by patient whereas non-malignant cells mix across patients^12,20^: tumor programs carry patient-specific variation that a recurrence vote filters out.

Basal-like tumors were coupled with proCAF across 151 patients. This confirms, patient by patient and from single-cell data, the association that the DeCAF study observed in bulk tumors, in which the more aggressive tumor subtype tends to carry the tumor-promoting CAF subtype^6^. The same direction was reported in merged atlases, in which basal-like cells co-occurred with myofibroblastic or activated stroma^23,24^, and in tissue sections, in which stromal regions rich in activated fibroblasts supported basal-like tumor cells^32^. Other single-cell studies found no relation between tumor subtype and the ratio of myofibroblastic to inflammatory CAFs^12^ or placed a myofibroblastic CAF program in a classical community^20^. Our comparison of gene lists explains these differences. Within the same patients, the coupling was present when tumor and CAF subtypes were scored with the master lists and absent when they were scored with lists derived from a single dataset. Whether the two compartments appear coupled therefore depends on the genes used to score them, and the master lists make the relationship measurable in single-cell data, so that the heterogeneity of the tumor and of its stroma can be studied together across cohorts.

Another finding is that treatment may shift both compartments. In the Hwang study, basal-like subclusters held 34.3% of epithelial cells in untreated and 11.8% in neoadjuvant-treated samples, and proCAF held 61.8% and 14.1% of CAFs. The source study likewise reported lower squamoid and myofibroblastic progenitor programs after chemoradiotherapy^20^, and stromal regions with few activated fibroblasts were enriched after chemotherapy^32^, whereas another cohort saw no shift of the tumor subtype with treatment^12^. Scoring further treated cohorts with the master lists will test whether therapy moves the tumor and the stroma together.

Our master lists are compact, which makes them usable beyond single-cell data. Classifiers built on a few gene pairs already assign tumor and CAF subtypes to single patient samples on clinical platforms^6,9^, and atlas-derived signatures have been used to score bulk cohorts and to deconvolve spatial transcriptomic data^24^. Genes selected for recurrence across datasets are candidates for such panels, because they were detected under every protocol represented here.

Our study has several limitations: 1) The proCAF and restCAF subclusters were called with the SCISSORS lists that also served as the comparator, so the CAF comparison is not independent of the calls; 2) We focused on the two CAF subtypes with established prognostic value, which were defined in one dataset; other CAF populations have a biological foundation, and their prognostic value and their place in this landscape remain to be tested; 3) Differential expression pooled cells across patients, an approach that is prone to false discoveries^39^, the patient consistency check rested on one or two eligible patients in several datasets; 4) The comparison of treated with untreated tumors comes from a single study with three eligible treated patients.

In summary, analyzing each dataset on its own and letting the datasets vote yields subtype gene lists that hold across the protocols with which PDAC single-cell data are generated. These master lists resolve basal-like and classical tumor cells and proCAF and restCAF across the atlas, and they reveal a coupling between the two compartments at the level of the patient, which provides a common reference for studying tumor and stromal heterogeneity in PDAC.

## Methods

### Datasets

We curated 15 datasets from 14 published single-cell or single-nucleus RNA-seq studies of human PDAC^6,12,16,20,21,25–30,32,33,40^ (**Supplementary Table 1**). Only primary tumor samples were used: normal pancreas samples (Peng), adjacent normal samples (Steele) and metastases (Lin, Lee, Werba) were excluded. The Hwang study compared untreated with neoadjuvant-treated tumors^20^; its untreated samples (Hwang U, 18 samples) and treated samples (Hwang T, 26 samples) were therefore analyzed as two datasets. For Zhou, the 21 patients profiled by single-cell RNA-seq were used, and the tissue pieces of each patient were pooled. Three datasets were enriched by design: Chan-Seng-Yue for epithelial cells by immunomagnetic negative selection, Leem for non-immune cells, and Grunwald, which consists of primary CAF cultures. UNC-sc was generated and first reported with the DeCAF study^6^. Count matrices or processed objects were obtained from the sources listed in **Supplementary Table 1**.

### Quality control

Data were loaded into Seurat (v5.2.0)^41^ and samples were merged per dataset. Genes detected in fewer than 3 cells (5 in Chan-Seng-Yue) were removed. Cells were filtered on the number of detected genes, the number of UMIs and the percentage of mitochondrial reads (**Supplementary Table 2**). The thresholds reported by the source study were adopted when they rested on biologically meaningful metrics, removed a reasonable number of cells and could be traced in the data. Otherwise, default thresholds were applied: at least 200 detected genes, and upper limits at the dataset median plus three median absolute deviations, rounded up. UNC-sc and Hwang were used as provided by the source studies, without further filtering. In Moncada, 722 cells with duplicated principal component coordinates were also removed. Doublets were not removed. After quality control, the 15 datasets contained 786,736 cells from 174 samples.

### First-round clustering and cell type annotation

Each dataset was clustered and annotated separately, without batch correction, so that the heterogeneity between studies was kept until subtype calls had been made within each dataset. Clustering used the PrepareData function of SCISSORS (v1.2.0)^18^: SCTransform normalization^42^ with 3,000 variable genes and regression of the percentage of mitochondrial reads, principal component analysis with 20 components, UMAP^43^, a nearest-neighbor graph with k equal to the rounded square root of the number of cells, and Louvain clustering^44^ at resolution 0.5.

Three sources of evidence were used to determine the label of a cluster. SingleR (v2.8.0)^45^ was run in cluster mode on log-normalized counts with a PDAC single-cell reference, whose labels were the primary evidence, and with the Human Primary Cell Atlas^46^ from celldex, whose labels were used to distinguish B cells, monocytes and macrophages. DECODER compartment weights^47^ and scores of published gene sets, computed with VAM^48^ and the Seurat AddModuleScore function^49^, were inspected together with canonical markers, and each cluster received one label after manual review. Labels were harmonized to 13 cell types for display; two labels found in a single dataset are shown as Other (**Fig. 1b**). Hwang U and Hwang T were clustered and annotated together and separated by treatment afterwards.

For the marker dot plot (**Fig. 1c**), counts were scaled to 10,000 per cell and log-transformed, averaged per cell type, and z-scored across the cell types of each dataset; dots show the mean across datasets of the z-score and of the percentage of expressing cells.

### Joint embedding of all datasets

For display, all 786,736 cells were embedded together. Counts were normalized with SCTransform per study on the 13,245 genes present in all 14 studies (3,000 variable genes, regression of the percentage of mitochondrial reads), 20 principal components were computed and corrected with Harmony^50^ with the study as the batch variable, and UMAP was computed on the corrected components (**Supplementary Fig. 1b, c**). No clustering was run on this embedding: cell type labels and subtype calls were carried over from the per-dataset analyses, which used uncorrected data throughout.

### Subclustering of epithelial cells and CAFs

All cells of the first-round clusters labeled epithelial or CAF were subclustered within each dataset. In UNC-sc, 22 epithelial-labeled cells that the DeCAF study had not called epithelial were removed. Grunwald has no epithelial cells, and the 13 CAFs of Moncada were not subclustered, which left 14 datasets per compartment. The selected cells were renormalized with SCTransform (3,000 variable genes) through the SCISSORS ReclusterCells function, and 20 principal components were used for UMAP and for the nearest-neighbor graph. Graph clustering followed the settings used for UNC-sc CAFs in the DeCAF study (57 neighbors, resolution 0.2)^6^: k was set to the rounded square root of the number of cells, which equals 57 in UNC-sc, and Louvain clustering was run at resolution 0.2 for CAFs and 0.3 for epithelial cells. For epithelial cells, per-cell basal-like and classical tumor weights were computed with DECODER using the TCGA PAAD reference.

### Subtype calls

CAF subclusters were scored with the SCISSORS proCAF, restCAF, apCAF and perivascular top 25 lists of the DeCAF study^6,18^, and epithelial subclusters with the Moffitt basal-like and classical tumor lists^5^. For each list, a module score was computed with AddModuleScore and averaged per subcluster. The relative score is the subcluster mean minus the unweighted mean over the subclusters of that dataset and compartment, and the call is the list with the highest relative score.

Calls were confirmed with a second source of evidence. For CAFs, marker genes of each subcluster were identified against the other CAF subclusters (Seurat FindAllMarkers, Wilcoxon test, positive markers only, detected in at least 20% of cells, log2 fold change above 0.25, adjusted *p* < 0.05). The markers that belong to each reference list were counted, and the marker-based call is the list with the most markers, with ties broken by summed log2 fold change. For epithelial cells, the mean DECODER basal-like and classical weights of each subcluster were expressed relative to the mean over subclusters, and the larger one gave the DECODER call. A CAF subcluster was usable when its relative-score call was proCAF or restCAF, equaled the marker-based call, and was supported by at least three markers. An epithelial subcluster was usable when its relative-score call equaled the DECODER call. Only usable subclusters entered the analyses below.

### Differential expression within datasets

In each dataset, cells of usable proCAF subclusters were compared with cells of usable restCAF subclusters, and cells of usable basal-like subclusters with cells of usable classical subclusters, using the SCISSORS FindFilteredMarkers function on SCTransform-normalized data (Wilcoxon test, positive markers, Bonferroni-adjusted *p* < 0.05). This function also removes genes that are among the 10% most expressed genes of any other cell type of the dataset; for CAFs, perivascular subclusters were treated as a separate cell type in this filter. Patients with at least 20 cells on each side were eligible for a consistency check: for each gene and eligible patient, the difference in log2 mean expression between the two sides was computed, and the gene was kept when the sign matched its subtype in more than half of the eligible patients. Three analyses could not be run. In Lee, the only CAF subcluster called proCAF by relative score had no marker gene in the proCAF list, which left no usable proCAF subcluster. Grunwald contains CAFs only, so the specificity filter, which needs the other cell types of a dataset, could not be applied. In Lin, no patient had 20 epithelial cells on each side.

### Master lists

The tumor master list was built from 12 datasets (UNC-sc, Peng, Werba, Chan-Seng-Yue, Zhang, Zhou, Leem, Steele, Elyada, Hwang U, Moncada and Lee) and the CAF master list from 11 (UNC-sc, Peng, Werba, Chan-Seng-Yue, Zhang, Zhou, Leem, Lin, Steele, Elyada and Hwang U). Hwang T, which consists of neoadjuvant-treated samples only, was not used to build either list and was kept as a held-out dataset for the comparisons below. Gene symbols were updated to current HGNC symbols with HGNChelper^51^, and only genes present in every dataset of the set were considered (14,365 genes for tumor and 15,862 for CAF). In each dataset and for each subtype, genes that passed the patient consistency check and were detected in at least 20% of the cells of that subtype were ordered by log2 fold change, and the first 100 were kept. Across datasets, each gene was ranked by the number of top 100 lists that contained it and then by its mean rank in those lists. The first 25 genes of each subtype form the master lists (**Supplementary Table 3**). *KIAA1217* was removed from the proCAF list after ranking because it is assigned to opposite CAF subtypes in the SCISSORS lists and in the DeCAF study.

### Leave-one-out comparison with the SCISSORS lists

For each scored dataset, the recurrence ranking was repeated without that dataset and the top 25 genes of each subtype were taken again. Hwang T was scored with lists built without Hwang U, and datasets that were not used to build a list were scored with the full list. The comparators were the SCISSORS top 25 lists: proCAF and restCAF for CAFs^6^ and basal-like and classical for tumor^18^. Gene share was computed for each usable subcluster of a subtype as the fraction of the list genes measured in the dataset that were detected in at least 20% of the subcluster’s cells, and averaged over those subclusters. Separation is the gene share in subclusters of the list’s own subtype minus the gene share in subclusters of the other subtype. Elyada was excluded from the comparison because the SCISSORS lists were derived from that dataset.

### Tumor–CAF subtype coupling

The analysis used the 11 datasets with differential expression results in both compartments. Every patient with usable CAFs and usable epithelial cells was included (151 patients). The proCAF fraction of a patient is the share of its usable CAFs that lie in proCAF subclusters, and the basal-like fraction is the share of its usable epithelial cells in basal-like subclusters; a fraction above 0.5 defined the majority subtype. The relative proCAF fraction is the proCAF fraction minus the mean of the dataset, which removes differences in the overall proCAF fraction between datasets. For list-based scores, each list gene was z-scored across the usable cells of the compartment in a dataset and the genes were averaged per cell; the CAF score is the proCAF minus the restCAF list score, the tumor score is the basal-like minus the classical list score, and patient values are means over cells. Master list scores used leave-one-out lists. Spearman correlations between tumor and CAF values across patients were computed in datasets with at least four patients (10 datasets, 148 patients) and pooled with a DerSimonian–Laird random-effects model^52^ on Fisher z-transformed correlations with variance 1.06 / (*n* − 3)^45^, using metafor^53^. In a sensitivity analysis restricted to patients with at least 20 usable cells in each compartment (9 datasets, 121 patients), the pooled correlation was 0.29 for subtype fractions and 0.30 for master list scores.

### Statistical analyses

Analyses were run in R 4.4.0. The master lists and the SCISSORS lists were compared across datasets with paired Wilcoxon signed-rank tests, one-sided for the alternative that the master list scores higher (gene share and separation, *n* = 12 or 13 datasets; per-dataset correlation, *n* = 9 datasets). Majority tumor and CAF subtypes were compared with an exact conditional Cochran–Mantel–Haenszel test stratified by dataset (*n* = 151 patients, 11 datasets), and the relative proCAF fraction with a two-sided Wilcoxon rank-sum test. *p* values were not adjusted across panels. Software: Seurat 5.2.0, SCISSORS 1.2.0, SingleR 2.8.0, celldex 1.16.0, decoderr 0.0.0.9000, harmony 2.0.5, uwot 0.2.3, HGNChelper 0.8.15, metafor 4.8.0 and ggplot2 3.5.2.

## Supporting information

Source data for all figures and supp. figures

## Ethics

This study analyzed previously published, de-identified human data. Ethics approval and informed consent were obtained in the original studies (**Supplementary Table 1**).

## Data availability

All datasets are publicly available under the accessions listed in **Supplementary Table 1**. Source data are provided with this paper.

## Code availability

The analysis and figure code is available at https://github.com/ericyangyz/pdac-single-cell-atlas.

## Supplementary figures

**Supplementary Figure 1:**
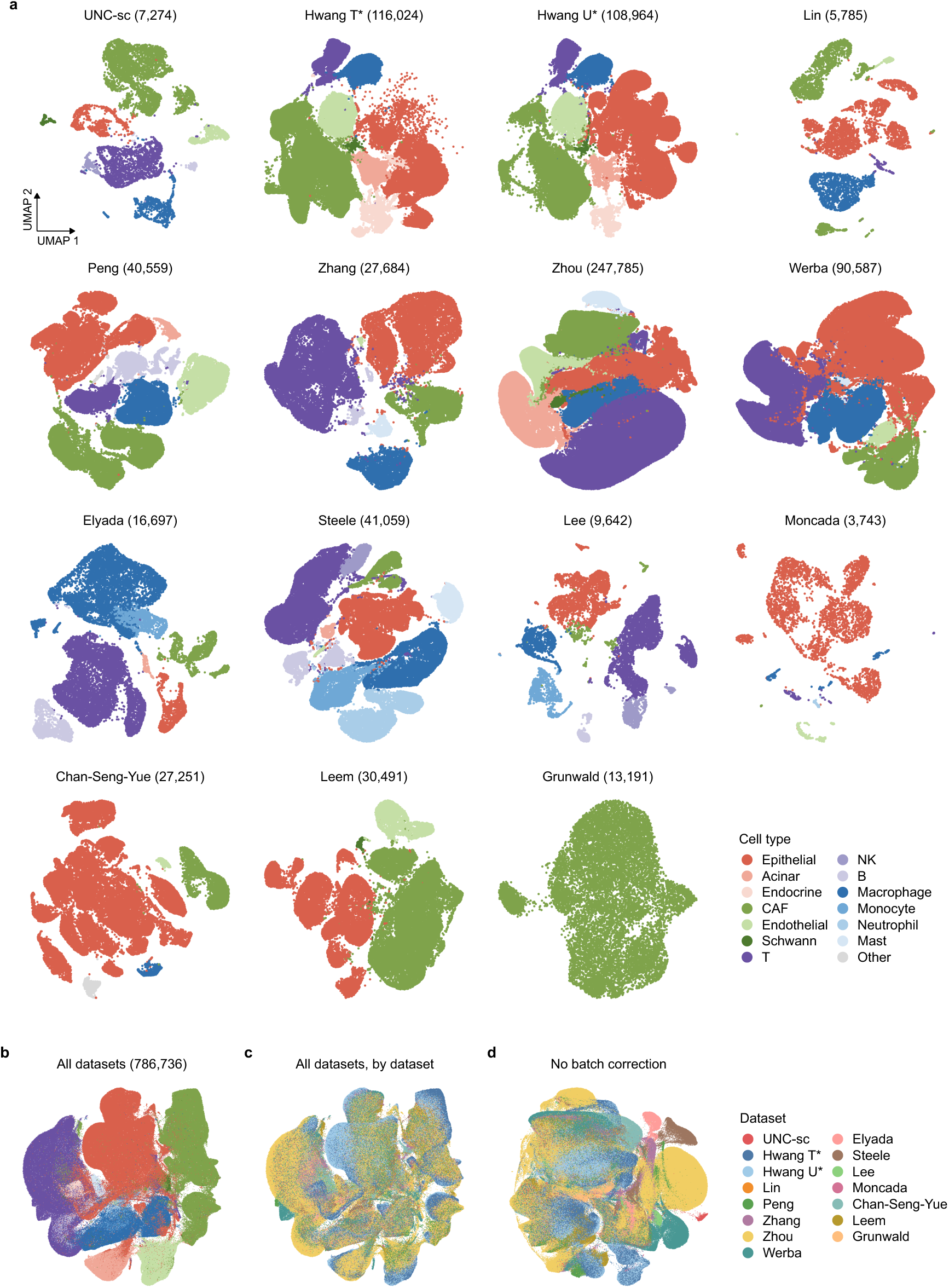
First-round clustering of each dataset and of all datasets together. **a.** UMAP of all cells in each dataset after quality control, colored by first-round cell type. Numbers in parentheses are cell counts, and Other refers to labels found in only one dataset. Hwang U and T are untreated and treated samples, and * marks snRNA-seq. **b.** UMAP of the cells of all 15 datasets together after Harmony correction for study, colored by cell type as in a. **c.** As in b, colored by dataset. **d.** As in c, without batch correction.

**Supplementary Figure 2:**
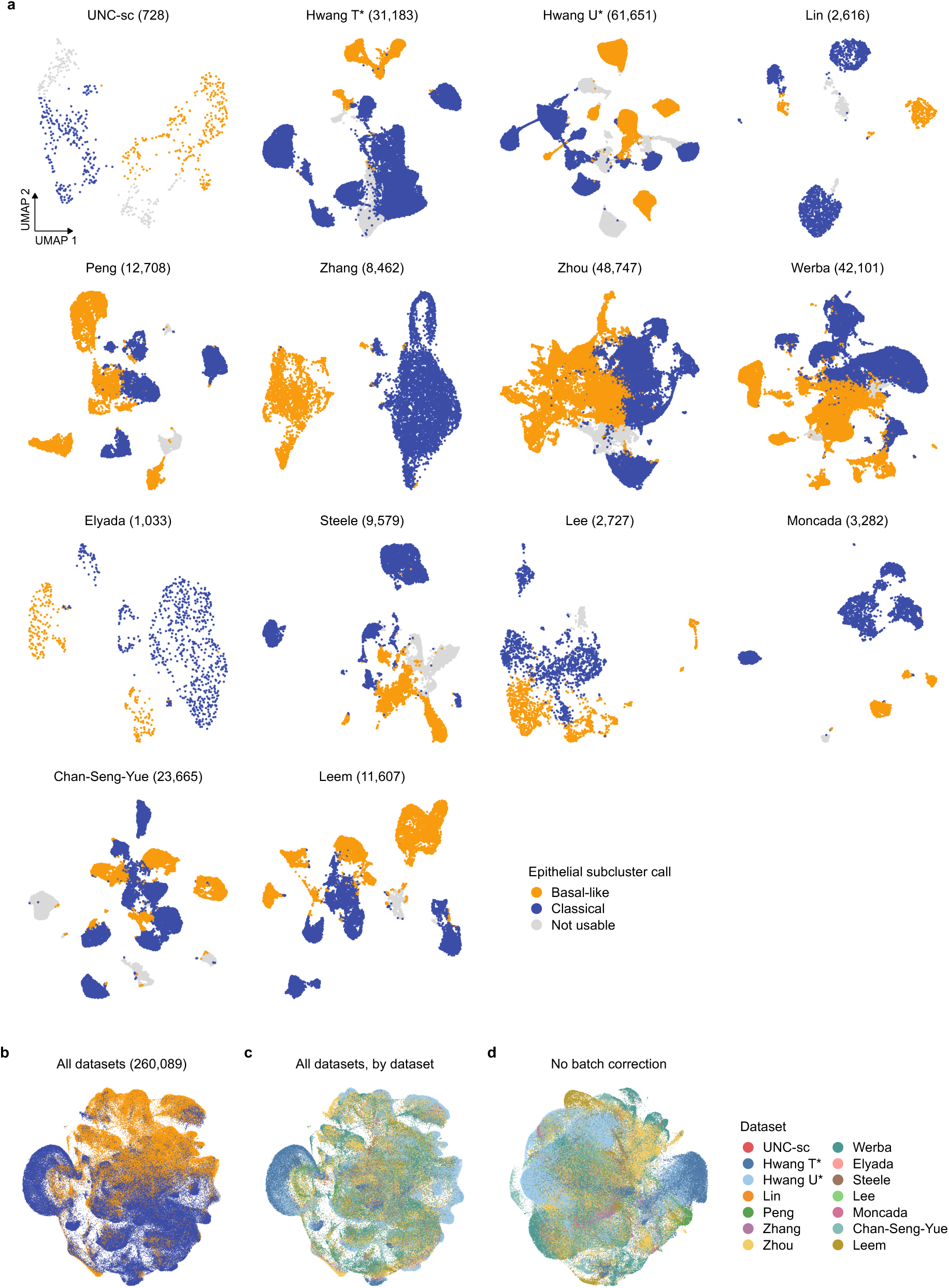
Epithelial subclusters of each dataset and of all datasets together. **a.** UMAP of epithelial cells in each dataset after subclustering, colored by subcluster call as in Fig. 3b. Numbers in parentheses are epithelial cell counts, and * marks snRNA-seq. **b.** UMAP of the epithelial cells of all 14 datasets together after Harmony correction for study, colored by subcluster call as in a. **c.** As in b, colored by dataset. **d.** As in c, without batch correction.

**Supplementary Figure 3:**
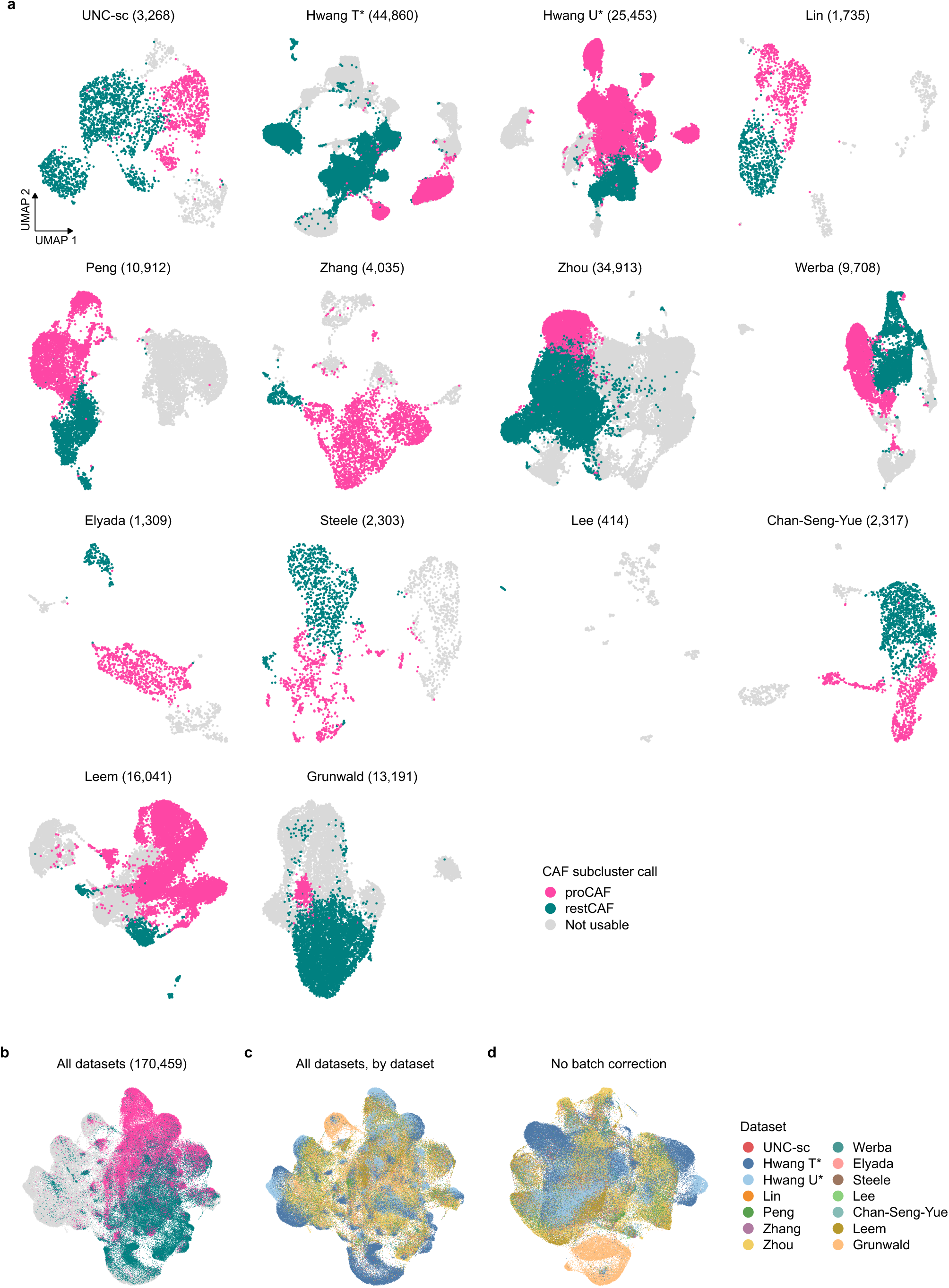
CAF subclusters of each dataset and of all datasets together. As in Supplementary Fig. 2, for CAFs (calls as in Fig. 4b).

**Supplementary Figure 4:**
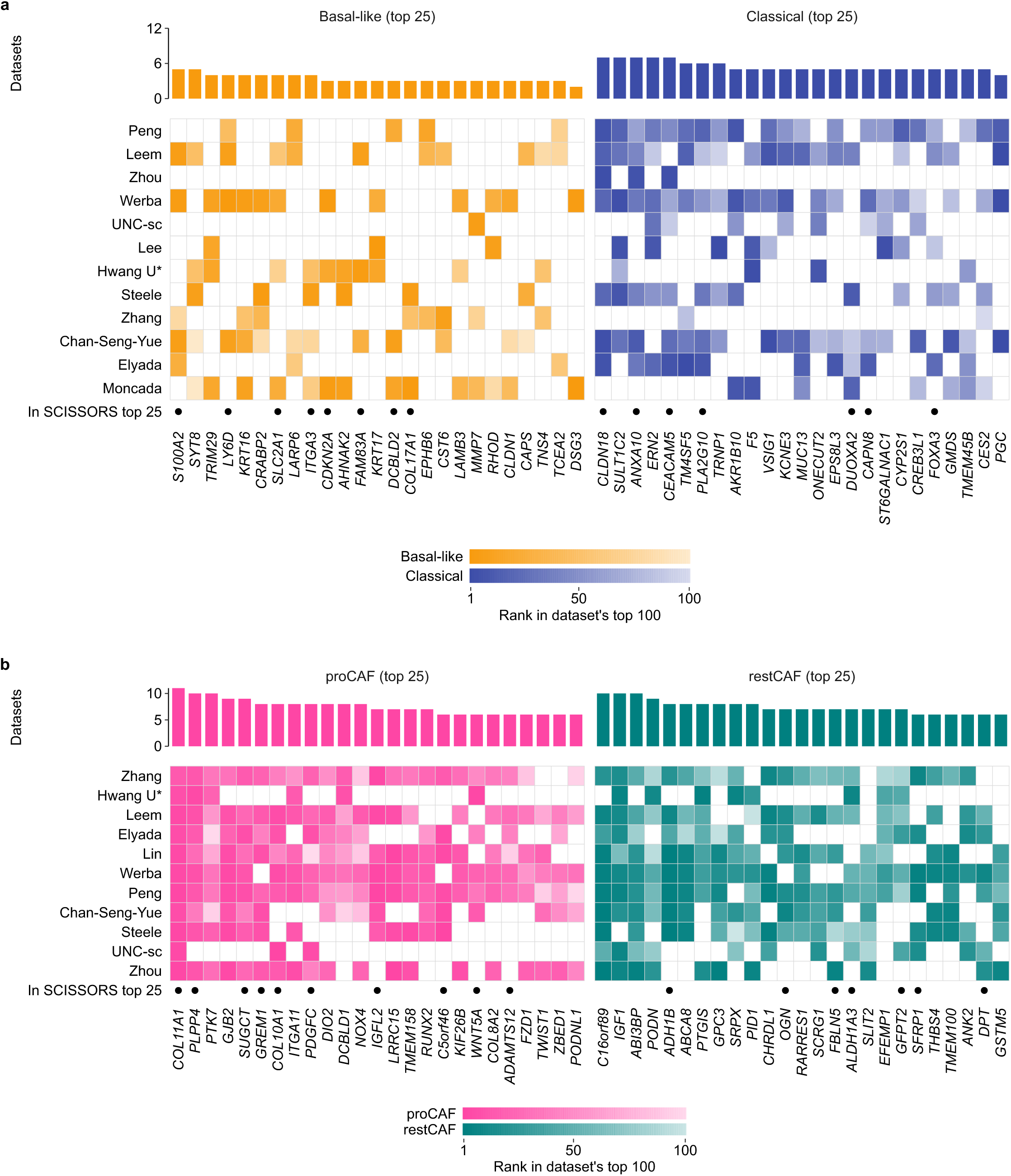
Master list genes across datasets. **a.** Top 25 genes on each side of the tumor master list. Bars show how many datasets have the gene in their top 100, tiles show its rank there (white, not in the top 100) and dots mark genes also in the SCISSORS top 25. **b.** As in a, for the CAF master list.

## Supplementary Tables

**Supplementary Table 1:** Single-cell datasets. Fifteen analysis units from 14 published studies; only primary PDAC samples were used (Subset used), except four normal adjacent tissue samples in Zhou. Treated, after neoadjuvant therapy. Dataset, name used in the figures; Study, first author and year of the source publication. Samples, cells, CAFs and epithelial cells are counted after quality control (Supplementary Table 2) and first-round annotation. Hwang U and Hwang T, untreated and treated samples of one study; sc, single-cell RNA-seq; sn and *, single-nucleus RNA-seq.

| **Dataset** | **Study** | **Accession** | **Technology** | **Subset used** | **Samples** | **Cells** | **CAFs** | **Epithelial cells** | **Enrichment** |
|---|---|---|---|---|---|---|---|---|---|
| UNC-sc | Peng 2026 | GSE311788 | sc | all | 6 | 7,274 | 3,268 | 750 | none |
| Hwang T* | Hwang 2022 | GSE202051 | sn, 10x 3' | treated | 26 | 116,024 | 44,860 | 31,183 | none |
| Hwang U* | Hwang 2022 | GSE202051 | sn, 10x 3' | untreated | 18 | 108,964 | 25,453 | 61,651 | none |
| Lin | Lin 2020 | GSE154778 | sc, 10x 3' v2 (one sample v1) | primary | 10 | 5,785 | 1,735 | 2,616 | none |
| Peng | Peng 2019 | CRA001160 | sc, 10x 3' v2 | PDAC (normal excluded) | 24 | 40,559 | 10,912 | 12,708 | none |
| Zhang | Zhang 2023 | GSE197177 | sc, 10x 3' | primary | 3 | 27,684 | 4,035 | 8,462 | none |
| Zhou | Cui Zhou 2022 | HTAN | sc | scRNA-seq cohort: 21 patients (14 treated), incl. 4 normal adjacent samples | 21 | 247,785 | 34,913 | 48,747 | none |
| Werba | Werba 2023 | GSE205013 | sc, 10x 3' v3 | primary | 17 | 90,587 | 9,708 | 42,101 | none |
| Elyada | Elyada 2019 | dbGaP phs001840 | sc | all | 6 | 16,697 | 1,309 | 1,033 | none |
| Steele | Steele 2020 | GSE155698 | sc, 10x | PDAC (adjacent normal excluded) | 17 | 41,059 | 2,303 | 9,579 | none |
| Lee | Lee 2021 | GSE156405 | sc, 10x | PDAC (metastases excluded) | 5 | 9,642 | 414 | 2,727 | none |
| Moncada | Moncada 2020 | GSE111672 | sc, inDrop | all | 2 | 3,743 | 13 | 3,282 | none |
| Chan-Seng-Yue | Chan-Seng-Yue 2020 | EGAD00010001811 | sc | resectable | 13 | 27,251 | 2,317 | 23,665 | epithelial enriched (immunomagnetic negative selection) |
| Leem | Kim 2024 | GSE194247 | sc, 10x 5' v1.1 | all | 5 | 30,491 | 16,041 | 11,607 | non-immune cells only |
| Grunwald | Grünwald 2021 | GSE166571 | sc, 10x 3' v3, MULTI-seq | 1 sample | 1 | 13,191 | 13,191 | 0 | primary CAF culture |

**Supplementary Table 2:** Cell quality control in each dataset. Final thresholds on genes detected per cell (nFeature), UMIs per cell (nCount) and percentage of mitochondrial reads (percent MT); none, no threshold. Median + 3 MAD, the dataset’s median plus three median absolute deviations, rounded up. Genes detected in fewer than 3 cells (5 in Chan-Seng-Yue) were removed. UNC-sc and Hwang were used as provided, without further filtering. Doublets were not removed. Hwang U and Hwang T, untreated and treated samples; *, single-nucleus RNA-seq.

| **Dataset** | **Genes per cell** | **UMIs per cell** | **Mitochondrial reads (%)** | **Other filters** |
|---|---|---|---|---|
| UNC-sc | none | none | none | none |
| Hwang T* | none | none | none | none |
| Hwang U* | none | none | none | none |
| Lin | > 1,000; < 5,600<sup>a</sup> | < 20,000 | < 18 | none |
| Peng | > 200; < 5,500<sup>a</sup> | none | < 10 | none |
| Zhang | > 200 | none | < 20 | none |
| Zhou | > 200; < 10,000 | > 300; < 10,000 | < 10 | none |
| Werba | > 1,000; < 11,000 | < 20,000 | < 18 | none |
| Elyada | > 200; < 3,600<sup>a</sup> | none | < 7<sup>a</sup> | none |
| Steele | > 200; < 6,900<sup>a</sup> | none | < 19<sup>a</sup> | none |
| Lee | > 200; < 3,900<sup>a</sup> | none | < 22<sup>a</sup> | none |
| Moncada | ≥ 200 | ≥ 1,000; ≤ 4,400<sup>a</sup> | ≤ 20 | Ribosomal reads ≤ 30%; 722 cells with duplicated PCA coordinates removed |
| Chan-Seng-Yue | ≥ 1,000; < 5,900<sup>a</sup> | none | ≤ 30 | Ribosomal reads ≤ 50% |
| Leem | ≥ 500; ≤ 6,800 | > 2,000; < 26,000 | < 10 | none |
| Grunwald | ≥ 200; ≤ 8,000 | > 200 | < 3 | none |

**Supplementary Table 3:** Master list genes. The 25 genes of each side of the tumor (Basal-like, Classical) and CAF (proCAF, restCAF) master lists, ranked by the number of datasets with the gene in their top 100 (of 12 for tumor and 11 for CAF), then by mean rank (Methods).

|  | Tumor subtype |  | CAF subtype |  |
| **Rank** | **Basal-like** | **Classical** | **proCAF** | **restCAF** |
|---|---|---|---|---|
| 1 | *S100A2* | *CLDN18* | *COL11A1* | *C16orf89* |
| 2 | *SYT8* | *SULT1C2* | *PLPP4* | *IGF1* |
| 3 | *TRIM29* | *ANXA10* | *PTK7* | *ABI3BP* |
| 4 | *LY6D* | *ERN2* | *GJB2* | *PODN* |
| 5 | *KRT16* | *CEACAM5* | *SUGCT* | *ADH1B* |
| 6 | *CRABP2* | *TM4SF5* | *GREM1* | *ABCA8* |
| 7 | *SLC2A1* | *PLA2G10* | *COL10A1* | *PTGIS* |
| 8 | *LARP6* | *TRNP1* | *ITGA11* | *GPC3* |
| 9 | *ITGA3* | *AKR1B10* | *PDGFC* | *SRPX* |
| 10 | *CDKN2A* | *F5* | *DIO2* | *PID1* |
| 11 | *AHNAK2* | *VSIG1* | *DCBLD1* | *CHRDL1* |
| 12 | *FAM83A* | *KCNE3* | *NOX4* | *OGN* |
| 13 | *KRT17* | *MUC13* | *IGFL2* | *RARRES1* |
| 14 | *DCBLD2* | *ONECUT2* | *LRRC15* | *SCRG1* |
| 15 | *COL17A1* | *EPS8L3* | *TMEM158* | *FBLN5* |
| 16 | *EPHB6* | *DUOXA2* | *RUNX2* | *ALDH1A3* |
| 17 | *CST6* | *CAPN8* | *C5orf46* | *SLIT2* |
| 18 | *LAMB3* | *ST6GALNAC1* | *KIF26B* | *EFEMP1* |
| 19 | *MMP7* | *CYP2S1* | *WNT5A* | *GFPT2* |
| 20 | *RHOD* | *CREB3L1* | *COL8A2* | *SFRP1* |
| 21 | *CLDN1* | *FOXA3* | *ADAMTS12* | *THBS4* |
| 22 | *CAPS* | *GMDS* | *FZD1* | *TMEM100* |
| 23 | *TNS4* | *TMEM45B* | *TWIST1* | *ANK2* |
| 24 | *TCEA2* | *CES2* | *ZBED1* | *DPT* |
| 25 | *DSG3* | *PGC* | *PODNL1* | *GSTM5* |

## References

1. Rahib, L. et al. Projecting cancer incidence and deaths to 2030: the unexpected burden of thyroid, liver, and pancreas cancers in the United States. Cancer Res. 74, 2913–2921 (2014).

2. Siegel, R. L., Kratzer, T. B., Wagle, N. S., Sung, H. & Jemal, A. Cancer statistics, 2026. CA. Cancer J. Clin. 76, e70043 (2026).

3. Groot, V. P. et al. Patterns, Timing, and Predictors of Recurrence Following Pancreatectomy for Pancreatic Ductal Adenocarcinoma. Ann. Surg. 267, 936–945 (2018).

4. Halbrook, C. J., Lyssiotis, C. A., Pasca di Magliano, M. & Maitra, A. Pancreatic cancer: Advances and challenges. Cell 186, 1729–1754 (2023).

5. Moffitt, R. A. et al. Virtual microdissection identifies distinct tumor- and stroma-specific subtypes of pancreatic ductal adenocarcinoma. Nat. Genet. 47, 1168–1178 (2015).

6. Peng, X. L. et al. DeCAF defines clinical fibroblast subtypes and multidimensional tumor-stroma crosstalk shaping prognosis and immunotherapy response. Cell Rep. Med. 7, 102611 (2026).

7. C, M., et al. Experimental microdissection enables functional harmonisation of pancreatic cancer subtypes. Gut 68, (2019).

8. Bailey, P. et al. Genomic analyses identify molecular subtypes of pancreatic cancer. Nature 531, 47–52 (2016).

9. Rashid, N. U. et al. Purity Independent Subtyping of Tumors (PurIST), A Clinically Robust, Single-sample Classifier for Tumor Subtyping in Pancreatic Cancer. Clin. Cancer Res. Off. J. Am. Assoc. Cancer Res. 26, 82–92 (2020).

10. Maurer, C. et al. Experimental microdissection enables functional harmonisation of pancreatic cancer subtypes. Gut 68, 1034–1043 (2019).

11. Raghavan, S. et al. Microenvironment drives cell state, plasticity, and drug response in pancreatic cancer. Cell 184, 6119–6137.e26 (2021).

12. Werba, G. et al. Single-cell RNA sequencing reveals the effects of chemotherapy on human pancreatic adenocarcinoma and its tumor microenvironment. Nat. Commun. 14, 797 (2023).

13. Rhim, A. D. et al. Stromal elements act to restrain, rather than support, pancreatic ductal adenocarcinoma. Cancer Cell 25, 735–747 (2014).

14. Özdemir, B. C. et al. Depletion of carcinoma-associated fibroblasts and fibrosis induces immunosuppression and accelerates pancreas cancer with reduced survival. Cancer Cell 25, 719–734 (2014).

15. Öhlund, D. et al. Distinct populations of inflammatory fibroblasts and myofibroblasts in pancreatic cancer. J. Exp. Med. 214, 579–596 (2017).

16. Elyada, E. et al. Cross-Species Single-Cell Analysis of Pancreatic Ductal Adenocarcinoma Reveals Antigen-Presenting Cancer-Associated Fibroblasts. Cancer Discov. 9, 1102–1123 (2019).

17. Sahai, E. et al. A framework for advancing our understanding of cancer-associated fibroblasts. Nat. Rev. Cancer 20, 174–186 (2020).

18. Leary, J. R. et al. S ub-C luster I dentification through S emi-S upervised O ptimization of R are-Cell S ilhouettes (SCISSORS) in single-cell RNA-sequencing. Bioinformatics 39, btad449 (2023).

19. Denisenko, E. et al. Systematic assessment of tissue dissociation and storage biases in single-cell and single-nucleus RNA-seq workflows. Genome Biol. 21, 130 (2020).

20. Hwang, W. L. et al. Single-nucleus and spatial transcriptome profiling of pancreatic cancer identifies multicellular dynamics associated with neoadjuvant treatment. Nat. Genet. 54, 1178–1191 (2022).

21. Chan-Seng-Yue, M. et al. Transcription phenotypes of pancreatic cancer are driven by genomic events during tumor evolution. Nat. Genet. 52, 231–240 (2020).

22. Chijimatsu, R. et al. Establishment of a reference single-cell RNA sequencing dataset for human pancreatic adenocarcinoma. iScience 25, 104659 (2022).

23. Oh, K. et al. Coordinated single-cell tumor microenvironment dynamics reinforce pancreatic cancer subtype. Nat. Commun. 14, 5226 (2023).

24. Loveless, I. M. et al. Human Pancreatic Cancer Single-Cell Atlas Reveals Association of CXCL10+ Fibroblasts and Basal Subtype Tumor Cells. Clin. Cancer Res. Off. J. Am. Assoc. Cancer Res. 31, 756–772 (2025).

25. Peng, J. et al. Single-cell RNA-seq highlights intra-tumoral heterogeneity and malignant progression in pancreatic ductal adenocarcinoma. Cell Res. 29, 725–738 (2019).

26. Lin, W. et al. Single-cell transcriptome analysis of tumor and stromal compartments of pancreatic ductal adenocarcinoma primary tumors and metastatic lesions. Genome Med. 12, 80 (2020).

27. Zhang, S. et al. Single cell transcriptomic analyses implicate an immunosuppressive tumor microenvironment in pancreatic cancer liver metastasis. Nat. Commun. 14, 5123 (2023).

28. Steele, N. G. et al. Multimodal mapping of the tumor and peripheral blood immune landscape in human pancreatic cancer. Nat. Cancer 1, 1097–1112 (2020).

29. Lee, J. J. et al. Elucidation of Tumor-Stromal Heterogeneity and the Ligand-Receptor Interactome by Single-Cell Transcriptomics in Real-world Pancreatic Cancer Biopsies. Clin. Cancer Res. 27, 5912–5921 (2021).

30. Moncada, R. et al. Integrating microarray-based spatial transcriptomics and single-cell RNA-seq reveals tissue architecture in pancreatic ductal adenocarcinomas. Nat. Biotechnol. 38, 333–342 (2020).

31. Cui Zhou, D., et al. Spatially restricted drivers and transitional cell populations cooperate with the microenvironment in untreated and chemo-resistant pancreatic cancer. Nat. Genet. 54, 1390–1405 (2022).

32. Grünwald, B. T. et al. Spatially confined sub-tumor microenvironments in pancreatic cancer. Cell 184, 5577–5592.e18 (2021).

33. Kim, S. et al. Integrative analysis of spatial and single-cell transcriptome data from human pancreatic cancer reveals an intermediate cancer cell population associated with poor prognosis. Genome Med. 16, 20 (2024).

34. Luecken, M. D. et al. Benchmarking atlas-level data integration in single-cell genomics. Nat. Methods 19, 41–50 (2022).

35. Gavish, A. et al. Hallmarks of transcriptional intratumour heterogeneity across a thousand tumours. Nature 618, 598–606 (2023).

36. Dominguez, C. X. et al. Single-Cell RNA Sequencing Reveals Stromal Evolution into LRRC15+ Myofibroblasts as a Determinant of Patient Response to Cancer Immunotherapy. Cancer Discov. 10, 232–253 (2020).

37. Krishnamurty, A. T. et al. LRRC15+ myofibroblasts dictate the stromal setpoint to suppress tumour immunity. Nature 611, 148–154 (2022).

38. Buechler, M. B. et al. Cross-tissue organization of the fibroblast lineage. Nature 593, 575–579 (2021).

39. Squair, J. W. et al. Confronting false discoveries in single-cell differential expression. Nat. Commun. 12, 5692 (2021).

40. Zhou Cui, D., et al. Spatially restricted drivers and transitional cell populations cooperate with the microenvironment in untreated and chemo-resistant pancreatic cancer. Nat. Genet. 54, 1390–1405 (2022).

41. Hao, Y. et al. Dictionary learning for integrative, multimodal and scalable single-cell analysis. Nat. Biotechnol. 42, 293–304 (2024).

42. Hafemeister, C. & Satija, R. Normalization and variance stabilization of single-cell RNA-seq data using regularized negative binomial regression. Genome Biol. 20, 296 (2019).

43. McInnes, L., Healy, J. & Melville, J. UMAP: Uniform Manifold Approximation and Projection for Dimension Reduction. Preprint at 10.48550/arXiv.1802.03426 (2020).

44. Blondel, V. D., Guillaume, J.-L., Lambiotte, R. & Lefebvre, E. Fast unfolding of communities in large networks. J. Stat. Mech. Theory Exp. 2008, P10008 (2008).

45. Aran, D. et al. Reference-based analysis of lung single-cell sequencing reveals a transitional profibrotic macrophage. Nat. Immunol. 20, 163–172 (2019).

46. Mabbott, N. A., Baillie, J., Brown, H., Freeman, T. C. & Hume, D. A. An expression atlas of human primary cells: inference of gene function from coexpression networks. BMC Genomics 14, 632 (2013).

47. Peng, X. L., Moffitt, R. A., Torphy, R. J., Volmar, K. E. & Yeh, J. J. De novo compartment deconvolution and weight estimation of tumor samples using DECODER. Nat. Commun. 10, 4729 (2019).

48. Frost, H. R. Variance-adjusted Mahalanobis (VAM): a fast and accurate method for cell-specific gene set scoring. Nucleic Acids Res. 48, e94–e94 (2020).

49. Tirosh, I. et al. Dissecting the multicellular ecosystem of metastatic melanoma by single-cell RNA-seq. Science 352, 189–196 (2016).

50. Korsunsky, I. et al. Fast, sensitive and accurate integration of single-cell data with Harmony. Nat. Methods 16, 1289–1296 (2019).

51. Oh, S. et al. HGNChelper: identification and correction of invalid gene symbols for human and mouse. F1000Research 9, 1493 (2020).

52. DerSimonian, R. & Laird, N. Meta-analysis in clinical trials. Control. Clin. Trials 7, 177–188 (1986).

53. Viechtbauer, W. Conducting Meta-Analyses in R with the metafor Package. J. Stat. Softw. 36, 1–48 (2010).

