## Supplementary material for "An integrated single-cell atlas resolves malignant and stromal subtype heterogeneity in pancreatic ductal adenocarcinoma": Source data for all figures and supp. figures: README.txt

Source data

An integrated single-cell atlas resolves malignant and stromal subtype heterogeneity in pancreatic ductal adenocarcinoma

One CSV file per figure panel. Files ending in _data.csv hold the values plotted in the panel; files ending in _tests.csv hold the statistical test results reported in it.

File	Panel	Content	Rows	Columns
fig1b_composition_data.csv	Fig. 1b	values plotted in the panel	99	dataset, cell_type, n_cells, share
fig1c_markers_data.csv	Fig. 1c	values plotted in the panel	182	cell_type, gene, mean_z, mean_pct
fig2a_umap_data.csv	Fig. 2a	values plotted in the panel	3268	cell, umap_1, umap_2, cluster_default, cluster_tuned, call
fig2b_genes_data.csv	Fig. 2b	values plotted in the panel	3268	cell, umap_1, umap_2, COL10A1, MEDAG, CDH19, MYH11
fig2c_concordance_data.csv	Fig. 2c	values plotted in the panel	49	cluster, decaf_label, n_cells, pct
fig2d_relscore_data.csv	Fig. 2d	values plotted in the panel	28	cluster, list, rel_score, is_call
fig2e_markercounts_data.csv	Fig. 2e	values plotted in the panel	28	cluster, list, n_markers, call, is_call
fig3b_epithelial_calls_data.csv	Fig. 3b	values plotted in the panel	40	dataset, class, n_cells, share
fig3c_loo_data.csv	Fig. 3c	values plotted in the panel	104	dataset, list, side, metric, value
fig3c_loo_tests.csv	Fig. 3c	statistical test results reported in the panel	4	metric, side, n, wins, ties, mean_diff, p_onesided, p_twosided
fig4b_caf_calls_data.csv	Fig. 4b	values plotted in the panel	41	dataset, class, n_cells, share
fig4c_loo_data.csv	Fig. 4c	values plotted in the panel	98	dataset, list, side, metric, value
fig4c_loo_tests.csv	Fig. 4c	statistical test results reported in the panel	4	metric, side, n, wins, ties, mean_diff, p_onesided, p_twosided
fig5a_majority_data.csv	Fig. 5a	values plotted in the panel	151	dataset, patient, n_fib, n_epi, basal_frac, procaf_frac, tumor, caf
fig5a_majority_tests.csv	Fig. 5a	statistical test results reported in the panel	1	panel, test, n, n_of, p
fig5b_relative_procaf_data.csv	Fig. 5b	values plotted in the panel	151	dataset, patient, tumor, caf, procaf_frac, dataset_mean, procaf_rel
fig5b_relative_procaf_tests.csv	Fig. 5b	statistical test results reported in the panel	1	panel, test, n, n_of, p
fig5c_rho_data.csv	Fig. 5c	values plotted in the panel	18	dataset, list, n, rho
fig5c_rho_tests.csv	Fig. 5c	statistical test results reported in the panel	1	panel, test, n, n_of, p
fig5d_forest_data.csv	Fig. 5d	values plotted in the panel	33	version, dataset, n, rho, lo, hi, p
suppS4a_gene_ranks_data.csv	Supplementary Fig. 4a	values plotted in the panel	600	gene, side, dataset, rank, n_datasets, in_scissors_top25
suppS4b_gene_ranks_data.csv	Supplementary Fig. 4b	values plotted in the panel	550	gene, side, dataset, rank, n_datasets, in_scissors_top25
